# Erythroferrone regulates intestinal epithelial homeostasis

**DOI:** 10.64898/2026.12.15.774195

**Authors:** Thanina Medjbeur, Ugo Sardo, Aurore Desquesnes, Manon Sotin, Lisa Cannizzo, Jean Personnaz, Frédérick Barreau, Léon Kautz

## Abstract

Erythroferrone (ERFE) is a key regulator of iron homeostasis during anemia and stress erythropoiesis. *Erfe* mRNA has also been detected in the gut where its potential function has never been investigated. Here, we show that *Erfe* mRNA is expressed in the intestinal, predominantly by cells located at the base of the crypts. *ERFE* expression is increased in the colon of patients with inflammatory bowel disease and in mice subjected to a colonic inflammation. *Erfe*-deficient mice developed a more severe colonic inflammation compared to wild-type animals during colitis. We report that ERFE stimulates the mTOR pathway and represses autophagy and that *Erfe*-deficient mice presented with impaired autophagy in the intestinal epithelium at baseline and during inflammation. As a result, β-catenin degradation is blunted in *Erfe-/-* intestinal epithelium resulting in increased epithelial proliferation, colonic crypt size and intestinal permeability. These results identify ERFE as a previously unrecognized regulator of intestinal homeostasis.

## INTRODUCTION

Erythroferrone (ERFE) is a secreted glycoprotein that belongs to the evolutionarily conserved C1q/TNF-related protein (CTRP) family^1^. ERFE has emerged as a critical regulator of iron homeostasis during anemia and expanded erythropoiesis^2^. ERFE is a stress hormone secreted by erythroid precursors in the bone marrow that acts as a ligand trap for the growth factors Bone morphogenetic proteins (BMP) 2 and 6 in the liver perisinusoidal space^2,3^. The binding of ERFE to BMPs prevents the activation of the BMP-SMAD signaling pathway, which in turn represses the transcription of the iron-regulatory hormone hepcidin in hepatocytes^2–5^. ERFE facilitates the recovery from anemia induced by bleeding, chronic inflammation or malaria ^2,6,7^. Conversely, the overproduction of ERFE contributes to secondary iron overload and severe clinical complications in inherited anemias such as thalassemia, myelodysplastic syndromes and congenital dyserythropoietic anemia^2,6,8–10^. ERFE was also described under the term myonectin as a skeletal muscle-derived myokine that regulates lipid metabolism and hepatic mTOR signaling and autophagy^11,12^. ERFE may also exert a regulatory function in bone remodeling, embryonic vascular and neuronal development, and kidney morphogenesis ^13–15^.

*Erfe* mRNA has also been detected in the duodenum and colon of adult mice^2^ but its function in the gastrointestinal tract has not been investigated. The intestinal epithelium is one of the most dynamic self-renewing tissues in mammals ^16^. Intestinal renewal initiates from epithelial stem cells (IESC) located at the base of the crypt and this process is tightly controlled by the Hedgehog, Wnt/β-catenin, Notch, and BMP signaling pathways that orchestrate epithelial cell proliferation, differentiation and apoptosis ^17^. A spatial BMP signaling gradient along the crypt/villus axis promotes epithelial differentiation and restricts proliferation ^18–20^, whereas locally secreted BMP antagonists such as Noggin and Gremlin-1 maintain intestinal stem cell activity at the base of the crypts^18,21,22^. Disruption of these regulatory networks impairs the integrity of the epithelium and increases the susceptibility to inflammatory bowel disease^23^.

Here, we describe ERFE as a new regulator of intestinal epithelial homeostasis, predominantly expressed by secretory and epithelial cells located at the base of the colonic crypts. Analysis of published transcriptomic datasets revealed that *ERFE* expression was increased in colon biopsies from patients with Crohn’s disease or ulcerative colitis. Interestingly, *Erfe*-deficient mice exhibited a markedly exacerbated intestinal inflammation compared to wild-type mice during colitis induced by dextran sulfate sodium (DSS), an effect that was independent of hematopoietic ERFE. We show that ERFE does not regulate the BMP signaling in the colon and that ERFE controls the mTOR pathway, autophagy and cellular proliferation in the intestinal epithelium.

## METHODS

### Animal models

Wild-type (WT) and *Erfe*-deficient mice on a C57BL/6J genetic background were housed at the Regional Center for Functional Exploration and Experimental Resources (CREFRE, US006) under specific pathogen-free conditions, with a 12-hour light-dark cycle with water and standard laboratory rodent chow diet (SAFE A04) ad libitum. Experimental procedures were performed at the age of 7-10 weeks. Animals were euthanized by cervical dislocation under anesthesia with ketamine-xylazine. Tissues samples intended for RNA analysis were sampled in RNAlater, snap-frozen in liquid nitrogen and stored at −80 °C. Tissue biopsies were fixed in 4% paraformaldehyde for 24 hours and embedded in paraffin. Blood was collected from the inferior vena cava into K EDTA-coated microtubes (Sarstedt). Hematological parameters were measured using a CELL-DYN Emerald hematology analyzer (Abbott).

### DSS-induced colitis

6-7 week-old mice were fed a low-iron diet (Ssniff, 10 mg iron/kg) for two weeks and administered 3% (w/v) dextran sulfate sodium (DSS; MP Biomedicals) in drinking water for 2 to 5 days and euthanized or switched to regular drinking water for an additional 3 days. Body weight was recorded daily and the weight loss was calculated relative to baseline body weight. Disease severity was assessed daily using a composite disease activity index (DAI)^24^ based on weight loss, presence of fecal blood, stool consistency and general appearance. The maximum possible score was 12 **(Supplemental Table 1)**. At euthanasia, the colon was examined macroscopically for adhesions, stool consistency, mucus, blood, ulceration, strictures, edema, hemorrhage and erythema. Scoring was adapted from ^25^ with a maximum possible macroscopic score of 17 **(Supplemental Table 2)**. Tissue sections (5 µm) were stained with hematoxylin and eosin. Histopathological severity was determined according to submucosal edema, vasculitis, mucosal architecture, inflammatory infiltration, muscularis thickening, crypt abscesses and goblet-cell depletion ^26^ **(Supplemental Table 3)**.

### Intestinal permeability

Intestinal permeability was assessed using 4-kDa fluorescein isothiocyanate-dextran (FD4; Sigma-Aldrich). FD4 was diluted in water and administered by oral gavage at a dose of 400 µg per gram of body weight. Mice were euthanized and blood was collected after 2 hours. Samples were centrifuged twice at 3,000 rpm for 5 min and serum was protected from light until analysis. Serum FD4 concentrations were determined by fluorimetry using a Varioskan plate reader (Thermo Fisher Scientific). Ileum and colon fragments from WT and *Erfe-/-* mice were mounted in Ussing chambers (Physiologic Instruments, San Diego, CA, USA). Tissues were bathed for 1 hour at 37 °C in oxygenated Ringer’s solution (140mM Na^+^, 5.2mM K^+^, 120mM Cl^−^, 25mM HCO_3_^−^, 1.2mM Ca^2+^, 2.4mM HPO_4_^2−^, 1.2mM Mg^2+^). 0.4 mg/mL of FD4 was added to the mucosal compartment. Permeability to FD4 was determined by measuring the fluorescence intensity in the serological compartment. Permeability was calculated as the ratio of flux/concentration, and expressed as pmol/h/cm^2^.

### Irradiation and bone marrow transplantation

Bone marrow cells were isolated from femurs and tibias of 8-week-old WT or *Erfe*-/- donor mice. Cells were resuspended in RPMI medium supplemented with 10% fetal bovine serum, passed through a 70-µm cell strainer and treated with ammonium-chloride-potassium lysis buffer (ACK; Gibco) to remove erythrocytes. Cells were then centrifuged at 250g for 5 min and resuspended in sterile 0.9% NaCl at a concentration of 5 × 10□cells/µl. Eight-week-old WT recipient mice received two 6.5-Gy doses of X-ray separated by 6 hours using an RS 2000 irradiator. On the following day, mice were administered 5 × 10□ bone marrow cells from either WT or *Erfe*-/- donors by intravenous injection at the retro-orbital plexus, generating WT-to-WT and *Erfe*-/--to-WT chimeras, respectively. Because irradiation induces transient immunosuppression, drinking water was supplemented with 40 mg/ml sulfamethoxazole and 8 mg/ml trimethoprim (Bactrim) for 28 days. Mice were allowed to recover for 12 weeks to ensure bone marrow reconstitution before experimental analysis.

### Fractionation of mouse intestinal epithelial cells

Collected colons were flushed with saline and reverted to expose the luminal surface. The tissue was filled with PBS, sealed at both ends and incubated in PBS containing 1.5 mM EDTA and 0.5 mM DTT three times for 30 minutes at 37 °C under agitation. After each incubation, the released epithelial cells were collected from the supernatants and replaced by fresh buffer. Cells were centrifuged at 1,500 rpm for 5 min at 4 °C, washed twice with PBS and resuspended in the appropriate extraction buffer, homogenized and stored at −80 °C.

### Immunohistochemistry and immunofluorescence

Paraffin-embedded tissue sections were deparaffinized in xylene and rehydrated in ethanol solutions. Antigen retrieval was performed in citrate buffer (pH 6.0) for 20 min at 95 °C, followed by permeabilization in 0.3% Triton X-100. For immunohistochemistry, endogenous peroxidase activity was blocked using BLOXALL solution (Vector Laboratories). Nonspecific binding was blocked with 2.5% normal horse serum. Sections were incubated overnight at 4 °C with primary antibodies (phospho-SMAD1 (Ser463/465)/SMAD5 (Ser463/465)/SMAD9 (Ser465/467) (D5B10, cat. no. 13820); Ki-67 (D3B5, cat. no. 9129S) from Cell signaling technology) in PBS (1 :100) containing 1% BSA. Signal was detected using the ImmPRESS HRP Anti-Rabbit IgG Polymer Kit and ImmPACT DAB substrate (Vector Laboratories). For immunofluorescence, staining was detected using an Alexa Fluor 594-conjugated secondary antibody, and nuclei were counterstained with DAPI. Controls lacking the primary antibody were processed in parallel.

### RNA in situ hybridization

*Erfe* transcripts were detected in 5-µm sections of mouse duodenum, jejunum, ileum and colon using the RNAscope assay (Biotechne). After deparaffinization and pretreatment with hydrogen peroxide, target-retrieval reagent and protease, sections were hybridized for 2 hours at 40 °C with multiple probes targeting nucleotides 2-1,137 of mouse *Erfe* mRNA (NM_173395.2). Signal was amplified according to the manufacturer’s protocol and detected using DAB.

### Production of recombinant ERFE

Full-length mouse *Erfe* cDNA was inserted into pFUSEN-hG2Fc (Invivogen) or pESG-IBA 104 expression vector (IBA Lifesciences) to generate recombinant ERFE protein fused to hIgG2 Fc fragment or a Twin-Strep tag, respectively. FreeStyle 293-F cells (Life Technologies) were grown in suspension and transiently transfected using FectoPRO reagent (Polyplus). Five days after transfection, conditioned media were harvested and supplemented with a protease inhibitor cocktail (Sigma-Aldrich). Recombinant ERFE was purified using HiTrap Protein A or HiTrap StrepTrap XT columns (Cytiva) on an ÄKTA Pure chromatography system and eluted with 0.1M Glycine pH 3.5 or 100 mM Tris-HCl, 150 mM NaCl, 1 mM EDTA and 50 mM biotin (pH 8), respectively. Eluted fractions were concentrated using Spin-X UF 20 centrifugal filters (Corning), and the purified protein was transferred into 0.9% NaCl. Protein purity was evaluated by Coomassie staining, and protein concentration was measured using the Pierce bicinchoninic acid assay (Thermo Fisher Scientific) or using a nanodrop and protein extinction coefficient.

#### Cell culture, treatment and transfection

Caco-2 cells were seeded at 1.5 × 10 □cells per well in DMEM GlutaMAX medium containing 10% fetal bovine serum (FBS), 1% non-essential amino acids and 1% penicillin-streptomycin and the medium was replaced every 2 days. Cells were cultured for an additional 6 days to promote differentiation and then treated overnight at 37 °C with recombinant ERFE (2 µg/ml) or the BMP receptor inhibitor LDN-193189 (100 nM). HT-29 cells were maintained in high-glucose DMEM GlutaMAX, 10% FBS and 1% penicillin-streptomycin. Cells were seeded in 12-well plates at 3 × 10□ cells per well and incubated overnight. Before treatment, cells were cultured for 16 hours in medium containing either 10%, 5% or 1% FBS to reduce baseline mTOR activity^27,28^. Cells were then treated for 30 min at 37 °C with recombinant ERFE (5 µg/ml) or insulin (100 nM), used as a positive control for mTOR activation.

HEK293T cells were transfected with the pcDNA3-GFP-LC3-RFP-LC3ΔG reporter, gift from Noboru Mizushima (Addgene plasmid # 168997) ^29^ using jetOPTIMUS reagent. Transfection complexes containing 0.3 µg plasmid DNA, 30 µl jetOPTIMUS buffer and 0.4 µl jetOPTIMUS reagent were incubated for 10 min at room temperature and added to cells in suspension. The culture medium was replaced after 4 hours. Treatments were initiated 48 hours after transfection. Cells were treated with rapamycin (250 nM) for 24 h. Where indicated, recombinant ERFE (5 µg/ml) and chloroquine (30 µM) were added during the final 2 and 15 hours of rapamycin treatment, respectively. Following treatment, cells were washed twice with PBS and fixed with 2% paraformaldehyde for 10 min. Nuclei were stained using ProLong mounting medium containing DAPI (Life Technologies). GFP and RFP fluorescence images and signal intensities were acquired using a Nikon fluorescence microscope and NIS-Elements D software.

### Three-dimensional mouse intestinal organoids

Intestinal crypts were isolated from the jejunum of 6-8 week-old mice. Jejunal tissue was washed with ice-cold Ca²⁺/Mg²⁺-free PBS containing 2% penicillin-streptomycin, opened longitudinally, fragmented and incubated in PBS containing 2 mM EDTA for 30 min at 4 °C. Crypts were released by mechanical dissociation, and villus-rich fractions were discarded. Crypt-enriched fractions were sequentially filtered through 100-µm and 70-µm cell strainers and collected by centrifugation. Crypts were embedded in Matrigel at 300-500 crypts per well in 24-well plates. Each well received a 40-µl Matrigel dome and 350 µl prewarmed ENR medium containing DMEM/F-12 (Gibco) supplemented with 2% penicillin/streptomycin, 2.5X GlutaMAX (Gibco), 1X B-27 (Gibco), 1X N-2 (Gibco), 20 ng/ml recombinant murine EGF (Gibco), 10 ng/ml murine FGF (PeproTech), 100 ng/ml Noggin (PeproTech) and 500 ng/ml recombinant mouse R-spondin 1 (PeproTech) after matrix polymerization. Organoids were maintained at 37 °C in 5% CO□, and the medium was replaced every 2-3 days. For passaging, organoids were recovered from Matrigel in ice-cold PBS and fragmented by mechanical dissociation. Fragments were centrifuged at 200g for 3 min at 4 °C, mixed with Matrigel and replated as 40-µl domes in 24-well plates. ENR medium was added after polymerization. Organoid budding was assessed four days after passaging. The number of buds on each visible organoid was counted manually from imaging of each well. Organoids were classified into three categories according to their bud count (0– 2, 3–4, or 5–8 buds per organoid) and the percentage of each category among the total number of organoids was calculated. Data were collected from three independent experiments with one to four wells per mouse per condition.

### Two-dimensional mouse intestinal organoids

Before monolayer formation, three-dimensional organoids were enriched in intestinal stem cells for at least 3 days in ENR-CV medium, consisting of ENR supplemented with 3 µM CHIR99021 (Sigma) and 1 mM valproic acid (Sigma). Organoids were then collected and mechanically dissociated. Twenty-four-well plates were coated for 1 hour at 37 °C with rat-tail collagen I (250 µg/ml; Sigma) and laminin (100 µg/ml; Sigma). Organoid fragments were seeded in ENR-CV medium and allowed to adhere for 30 min at 37 °C. ENR-CV medium containing 10 µM Y-27632 (Santa Cruz Biotechnology) was then added to reduce dissociation-induced anoikis. The following day, the medium was replaced with ENR supplemented with 10 µM Y-27632 and subsequently renewed daily. Monolayers were maintained for up to 4 days before analysis.

### Human colonic three-dimensional organoid culture

Human colonic resection specimens were transported on ice in Custodiol solution. The human organoid line used in this study was derived from a patient included in the COLIC collection, registered under declaration number DC-2015-2443 with French research ethics committee reference number 1-16-13. Tissues were washed with Ca²⁺/Mg²⁺-free PBS, and the mucosa was isolated and incubated four times for 5 min at room temperature in PBS containing normocin, amphotericin B and gentamicin. The mucosa was cut into approximately 5-mm fragments, washed three times for 5 min in 10 mM DTT and incubated in 8 mM EDTA for 1 hour at 4 °C with agitation. Crypts were released by vigorous shaking, collected in medium containing 5% fetal bovine serum and centrifuged at 40g for 2 min. After washing, intact crypts and crypt-base fragments were counted and embedded in Matrigel. Approximately 50 crypts were seeded in 25 µl Matrigel in 48-well plates, or 20 crypts in 10 µl Matrigel in 96-well plates. After polymerization for 20 min at 37 °C, organoids were cultured in complete medium based on Advanced DMEM/F12 supplemented with GlutaMAX, HEPES, N2, B27, R-spondin, nicotinamide, Noggin, EGF, gastrin, SB202190, prostaglandin E2 and Wnt3a-conditioned medium. N-acetylcysteine, LY2157299 and Y-27632 were additionally included during initial plating. Cultures were maintained at 37 °C, and the medium was replaced every 2 days. After 10 days of culture with or without 2 µg/mL TST-ERFE, human organoids in four technical replicate wells were imaged using an Opera Phenix, and the area of each organoid was measured using ImageJ.

### Western blotting

Protein concentrations were measured using the Pierce BCA or Micro BCA Protein Assay Kit (Thermo Fisher Scientific). Protein extracts were mixed with Laemmli buffer containing β-mercaptoethanol and heated at 95 °C for 10 min. Proteins were separated on 10% SDS-polyacrylamide gels and transferred onto 0.2-µm nitrocellulose membranes using a Trans-Blot semi-dry system (Bio-Rad) at 25 V and 1.3 A for 7 min. Membranes were blocked for 1 hour at room temperature in Tris-buffered saline containing 0.15% Tween 20 (TBST) containing 5% non-fat milk and incubated overnight at 4 °C with primary antibodies against SMAD5 (EP619Y, Abcam ab40771), phospho-SMAD1 (Ser463/465)/SMAD5 (Ser463/465)/SMAD9 (Ser465/467) (D5B10, Cell Signaling Technology CST 13820); GAPDH (14C10, CST 2118); β-catenin (D10A8, CST 8480); HDAC1 (CST 2062); profilin-1 (CST 3237); phospho-S6 (Ser235/236) (D57.2.2E, CST 4858); total S6 (5G10, CST 2217); total 4E-BP1 (53H11, CST 9644), phospho-4E-BP1 (Thr37/46) (236B4, CST 2855), LC3B (CST 2775), SQSTM1/p62 (CST 5114), pULK1 Ser757 (14202), total ULK1 8054), LAMP1 (ab25245), total p70 S6 kinase (CST 9202), phospho-p70 S6 kinase (Thr389) (108D2, CST 9234), total SAPK/JNK (CST 9252) and phospho-SAPK/JNK (Thr183/Tyr185) (81E11, CST 4668). Membranes were washed 3 times with TBST and incubated for 2 hours with HRP-conjugated secondary antibodies. Signal was revealed using ECL or FemtoPro chemiluminescent substrates and acquired with a ChemiDoc XRS+ system (Bio-Rad). Band intensities were quantified using Image Lab software.

### Gene-expression analysis

Total RNA was extracted from mouse tissues or cultured cells using TRIzol-chloroform phase separation, precipitated with isopropanol and washed with 70% ethanol. For DSS-treated mice, polyadenylated RNA was purified using the Dynabeads mRNA DIRECT Purification Kit (Thermo Fisher Scientific). Complementary DNA was synthesized using M-MLV reverse transcriptase (Promega) and quantitative PCR was performed using SYBR Green (TAKYON, Eurogentec) on a LightCycler 480 system (Roche) using the following primers:

*Hprt*: F 5’-CTGGTTAAGCAGTACAGCCCCAA-3’; R 5’-CGACAGGTCCTTTTCACCAGC-3’ *Erfe*: F 5’-ATGGGGCTGGAGAACAGC-3’; R 5’-TGGCATTGTCCAAGAAGACA-3’ *Wdfy1*: F 5’-TGTGAGCAGCCCTTCTTCTG-3’; R 5’-CCATGACGGGGTAACTGGAC-3’ *Tnfα*: F 5’-AATGGCCTCCCTCTCATCAG-3’; R 5’-GCTACGACGTGGGCTACAGG-3’ *Ifnγ*: F 5’-CAGCAACAGCAAGGCGAAA-3’; R 5’-AGCTCATTGAATGCTTGGCG-3’ *Il17a*: F 5’-TCCAGAAGGCCCTCAGACTA-3’; R 5’-CAGGATCTCTTGCTGGATG-3’ *Il10*: F 5’-AGGCGCTGTCATCGATTTCTC-3’; R 5’-TGCTCCACTGCCTTGCTCTTA-3’ *Id1*: F 5’-ACCCTGAACGGCGAGATCA-3’; R 5’-TCGTCGGCTGGAACACATG-3’ *Id2*: F 5’-CTGAGCTTATGTCGAATGATAGCA-3’; R 5’-TGGTGAAATGGCTGATAACAAAAG-3’ *Id3*: F 5’-ATCTCCCGATCCAGACAGCTG-3’; R 5’-GTGGCAAAAGCTCCTCTTGTCC-3’ *Smad7*: F 5’-ATCTCCCGATCCAGACAGCTG-3’; R 5’-GTGGCAAAAGCTCCTCTTGTCC-3’ *HPRT*: F 5’-TGCTTTCCTTGGTCAGGCAG-3’; R 5’-AAGCTTGCGACCTTGACCAT-3’ *ID1*: F 5’-ATCAGCATCCTGTCCTTGCAG-3’; R 5’-CCACACAGTGCTTTGCTGTCAT-3’ *ID2*: F 5’-ATCAGCATCCTGTCCTTGCAG-3’; R 5’-CCACACAGTGCTTTGCTGTCAT-3’ *ID3*: F 5’-TTCCCATCCAGACAGCCGA-3’; R 5’-CCGAGTCAGTGGCAAAAGCTC-3’ *SMAD7*: F 5’-GCCTTCCTCCGCTGAAACAG-3’; R 5’-GATCCCCAGGCTCCAGAAGAA-3’

Transcript abundance was normalized to the reference gene *Hprt* and represented as a difference between reference and target genes within each group of mice (−ΔCt) ± standard error of the mean (SEM) or Log transformed data (2^ΔΔCt^) showing expression relative to control conditions.

### RNA Sequencing

Pair-end RNA sequencing was performed by BGI DNA company (China). Briefly, colon from 8 weeks-old WT and *Erfe-/-* mice (n=5 per genotype) were scraped and total colon epithelium mRNA was isolated. After quality control, bulk mRNA was sequenced using BGI DNBSEQ platform. After filtering, clean reads (150 bases) were aligned to mouse genome (mm39) using HISAT. Bowtie2 software was used to align the clean reads to the reference genes. Identification of differentially expressed genes was performed using Dr Tom software.

### Statistical analysis

Statistical significance was assessed by Student’s t-test, one or two-way analysis of variance (ANOVA) using Prism 11 (GraphPad).

### Data Sharing statement

Detailed methods and additional data are available as supplemental material with the online version of this article.

## RESULTS

### Erythroferrone expression is enriched at the base of intestinal crypts

*Erfe* mRNA expression has been observed in the total RNA fractions of mice colon and duodenum biopsies^2^. To study its expression in the gastrointestinal tract, we isolated the intestinal epithelium from the duodenum, jejunum, ileum and colon of C57BL/6 wild-type mice. *Erfe* expression increased gradually from the duodenum to the jejunum, the ileum and the colon **(Figure 1A)**. *In situ* hybridization of intestinal sections indicated that *Erfe* is specifically expressed in cells located at the base of the crypts **(Figure 1B)**. Retrospective analysis of publicly available single-cell RNA-sequencing dataset GSE92332 from crypt-enriched epithelial preparations of the mouse small intestine ^30^ confirmed that *Erfe* expression was most prominent in transit-amplifying and goblet cells **(Figure 1C)**. *Erfe* expression was also detected in enterocyte progenitors, stem cells and Paneth cells, and was much lower in tuft cells and enteroendocrine cells. *Erfe* transcripts were nearly undetectable in mature enterocytes. We therefore examined the expression of *ERFE* in the colon of patients with inflammatory bowel disease (IBD), comprising Crohn’s disease (CD) and ulcerative colitis (UC), which represents a major and growing global health burden affecting more than seven million people worldwide ^31^. IBD is characterized by chronically relapsing intestinal inflammation and progressive epithelial damage ^32^. Interestingly, *ERFE* mRNA expression was elevated in colon of patients with UC **(Figure 1D)** and with CD and normalized during inactive or remission phases **(Figure 1E)**. These results indicate that *Erfe* is preferentially expressed in crypt-resident proliferative and secretory epithelial populations and that its expression is increased during active IBD.

**Figure 1:**
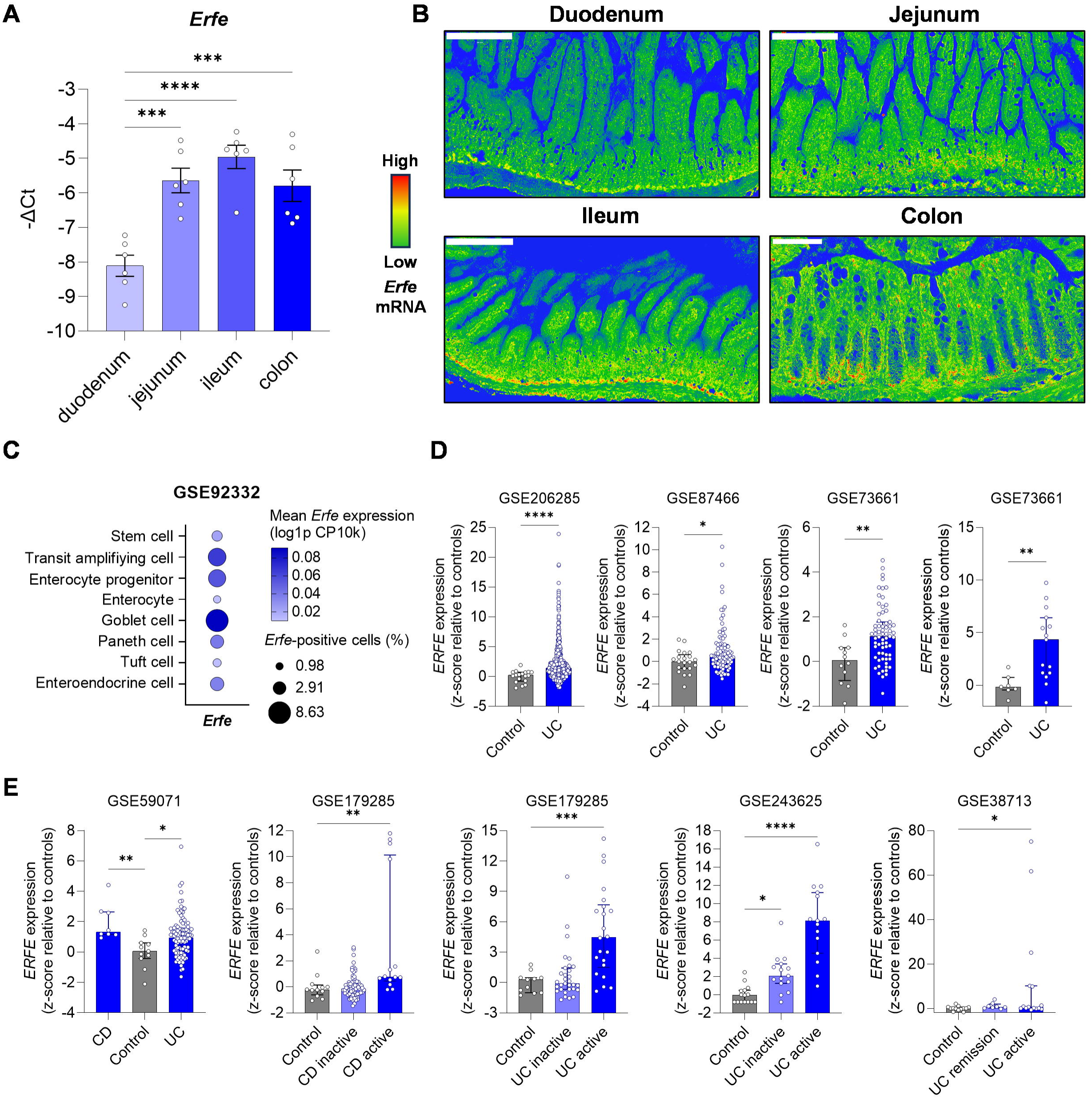
Erythroferrone expression in the intestinal epithelium of mice and patients with inflammatory bowel disease. (A) *Erfe* mRNA expression in the epithelial fraction from the duodenum, jejunum, ileum and colon of 8-week-old C57BL/6J mice. Data shown are means ± s.e.m of -ΔCt and were compared between each segment and the duodenum in tissue fractions by One-way ANOVA followed by Holm-Šídák’s multiple-comparisons test. (B) In situ hybridization for *Erfe* mRNA in the duodenum, jejunum, ileum (scale bar = 200µm) and colon (scale bar = 100µm) shown as gradient-map visualizations of Bright field imaging with *Erfe* detection in orange. (C) Dot plot showing *Erfe* mRNA expression in the single-cell RNA-sequencing dataset GSE92332. (D-E) *ERFE* mRNA expression in publicly available human intestinal transcriptomic datasets. Expression is reported as z-scores relative to the control group within each dataset and summarized as medians with interquartile ranges. (D) Independent groups were compared using the Mann–Whitney *U* test. (E) Overall differences were assessed using the Kruskal-Wallis test, and *P* values for prespecified pairwise comparisons were adjusted using Holm’s method. CD: Crohn’s disease. UC: ulcerative colitis. *P<0.05, **P<0.01, ***P<0.001, ****P<0.0001.

### Deletion of erythroferrone exacerbates DSS-induced colitis

We therefore assessed the pathophysiological contribution of ERFE under conditions of epithelial injury in a mouse model of colitis induced by dextran sodium sulfate (DSS) ^33^. Similar to patients with IBD, *Erfe* expression increased gradually in the colon of mice exposed to 3% DSS in drinking water for 5 days, followed by regular drinking water for 3 days compared to control mice that were given access to regular water **(Figure 2A)** and correlated with disease activity index (Pearson’s r=0.359, p=0.0438) **(Figure 2B)**. This correlation was strongest after 5 days, which corresponds to the peak of the inflammation (r=0.758, p=0.0293) **(Figure 2C)**. We therefore compared the inflammatory response of WT and *Erfe -/-* mice to DSS-induced colitis. *Erfe -/-* mice exhibited a more pronounced body-weight loss than WT mice after 3 days and an elevated disease activity index reflecting altered stool consistency and intestinal bleeding one day after DSS exposure **(Figure 2D, E)**. Consistent with colonic inflammation and tissue damage, *Erfe*-deficient mice showed reduced colon length and greater macroscopic scores compared to WT mice **(Figure 2F, G)**. Of note, *Erfe -/-* mice developed extensive hemorrhagic lesions in the cecum and colon **(Figure 2H)**. Histological assessment of colon sections confirmed that *Erfe -/-* mice showed higher microscopic scores than WT mice, characterized by a marked disruption of the mucosal architecture, crypt abscesses, immune-cell infiltration and goblet-cell loss, edema and increased thickness of the intestinal muscle layer **(Figure 2I)**. By day 8, as some individuals showed signs of epithelial repair in both *Erfe -/-* and WT mice, the overall histological scores of *Erfe -/-* mice were comparable to those of WT animals. Administration of 4-kDa FITC showed that *Erfe-/-* mice also exhibited a higher intestinal permeability compared to WT mice **(Figure 2J)**. To determine whether the increased susceptibility of *Erfe*-deficient mice to DSS-induced colitis was associated with an altered mucosal immune response, we examined the expression of transcripts encoding cytokines of the Th1 and Th17 response ^34^. In WT mice, *Tnfα* and *Il17a* expression increased at day 2, decreased at day 5, and increased again during the recovery phase at day 8 **(Supplementary figure 1)**. In contrast, *Infγ* expression increased progressively and reached its highest level at day 5, coinciding with peak disease activity, before declining at day 8. The expression profiles were comparable between WT and *Erfe* -/- mice, indicating that the aggravated phenotype of *Erfe* -/- mice was not associated with increased expression of canonical Th1 or Th17-related cytokines. *Il10* expression remained stable during the early phase of DSS exposure but increased slightly by day 8 only in *Erfe*-/- mice, potentially reflecting a compensatory regulatory response during disease resolution. To examine whether the increased susceptibility of *Erfe-/-* mice to colitis resulted from the loss of ERFE in the hematopoietic compartment, we generated bone-marrow chimeras by reconstituting lethally irradiated WT recipients with bone marrow from either WT or *Erfe*-/- donors (WT→WT and *Erfe*-/-→WT, respectively). Age-matched non-chimeric WT and *Erfe*-/- mice were included as controls, and all groups were exposed to DSS for 5 days **(Supplemental Figure 2).** At day 5, *Erfe* was expressed in the bone marrow and spleen of non-chimeric WT and WT→WT mice, whereas its expression was undetectable in non-chimeric *Erfe*-/- and *Erfe*-/-→WT mice, thus confirming the transplantation. While non-chimeric *Erfe*-/- mice developed a more severe colitis than WT controls, as indicated by greater body-weight loss, increased disease activity index, reduced colon length, and higher macroscopic scores at day 5, disease severity did not differ between WT→WT and *Erfe*-/- →WT chimeras. These results indicate that ERFE exerts a tissue-protective function by maintaining epithelial barrier integrity and that this effect is not mediated by ERFE derived from the hematopoietic compartment.

**Figure 2:**
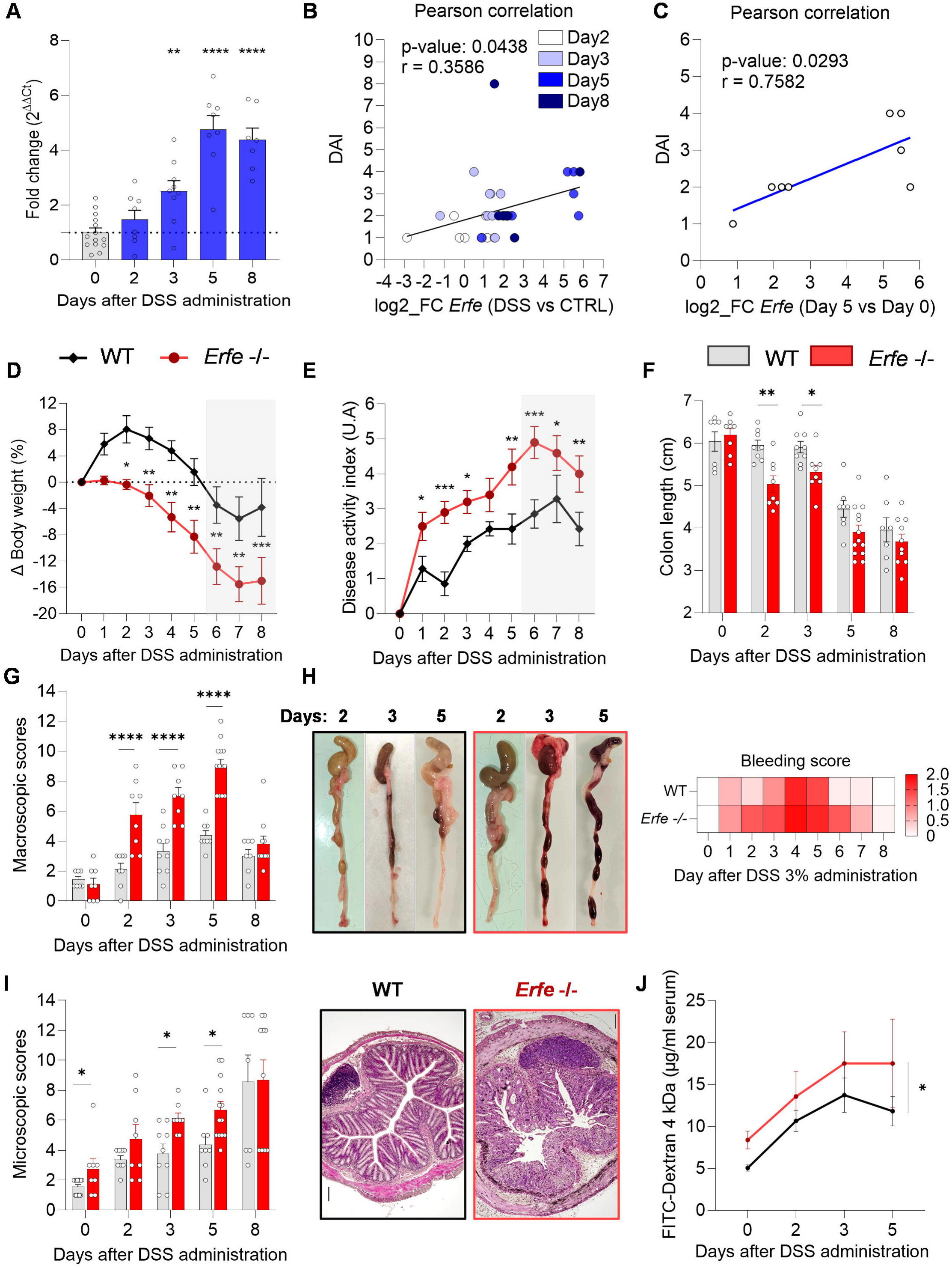
ERFE exerts a protective function during DSS-induced colitis. (A) *Erfe* mRNA expression in the colon of WT mice subjected to dextran sulfate sodium (DSS)-induced colitis relative to untreated mice at day 0. (B) Pearson correlation between *Erfe* expression and the disease activity index (DAI) during DSS-induced colitis and (C) at day 5. Body weight change relative to day 0 (D) and DAI (E) in DSS-treated WT and *Erfe*-/- mice. (F) Colon length in WT and *Erfe*-/- mice. (G) Quantification of macroscopic disease scores. (H) Representative images of the cecum and colon of WT and *Erfe*-/- mice and corresponding heatmap of intestinal bleeding scores in WT and *Erfe*-/- mice. (I) Hematoxylin and eosin (H&E) staining of colonic sections from WT and *Erfe*-/- mice 5 days after DSS administration. (J) Plasma 4-kDa FITC-dextran concentrations 2 hours after FD4 administration during DSS-induced colitis. Data are means ± sem and were compared (A) to control condition by One-way ANOVA followed by Holm-Šídák’s multiple-comparisons test or (D, E, F, G, I, J) between samples by two-way ANOVA followed by Holm-Šídák’s multiple-comparisons test. *P<0.05, **P<0.01, ***P<0.001, ****P<0.0001.

### Transcriptomic profiling of ERFE-deficient intestinal epithelium

We next investigated the mechanisms triggered by ERFE in the colonic epithelium. *Erfe* expression colocalized with other known BMP antagonists at the base of colonic crypts^35,36^ but the phosphorylation level of the effectors SMAD1/5/9 (pSMAD1/5/9) increased gradually along the crypt-to-surface axis in WT and *Erfe*-/- colonic sections **(Supplemental Figure 3A-C)**. In contrast with the BMP receptor inhibitor LDN-192189 ^37^, treatment of two-dimensional mouse intestinal organoids or human Caco-2 cells with recombinant ERFE did not influence the expression of the canonical BMP target genes *ID1, ID2, ID3,* or *SMAD7* **(Supplemental Figure 3D-E)**. Collectively, these results indicate that ERFE does not regulate the BMP signaling in the colonic epithelium. To decipher the role of ERFE in the intestinal epithelium, we performed bulk RNA sequencing on total RNAs isolated from colonic epithelial cells of WT and *Erfe*-deficient mice. Differential expression analysis identified 610 genes altered in the absence of *Erfe*, of which 282 were upregulated and 328 were downregulated in comparison to WT mice **(Figure 3A-B)**. Pathway analysis indicated that *Erfe-/-* epithelium showed disturbed autophagy and mTOR signaling **(Figure 3C)**. Indeed, expression of transcripts encoding proteins involved in the initiation of autophagy (*Ulk1* and *Atg13*), phagophore nucleation and organization (*Pik3c3* and *Zfyve1*), autophagosome formation and maturation (*Rab33b* and *Gabarapl1*) and mTOR inhibitors (e.g. *Deptor* and *Tsc1*) was increased in the epithelium of *Erfe-/-* mice compared to WT mice whereas expression of the mTOR sensor *Slc38a9*, which couples lysosomal amino-acid availability to mTORC1 activation, was reduced **(Figure 3D)**. Interestingly, mTORC1 coordinates cellular homeostasis by promoting protein translation and other anabolic processes and by suppressing autophagy^38^.

**Figure 3:**
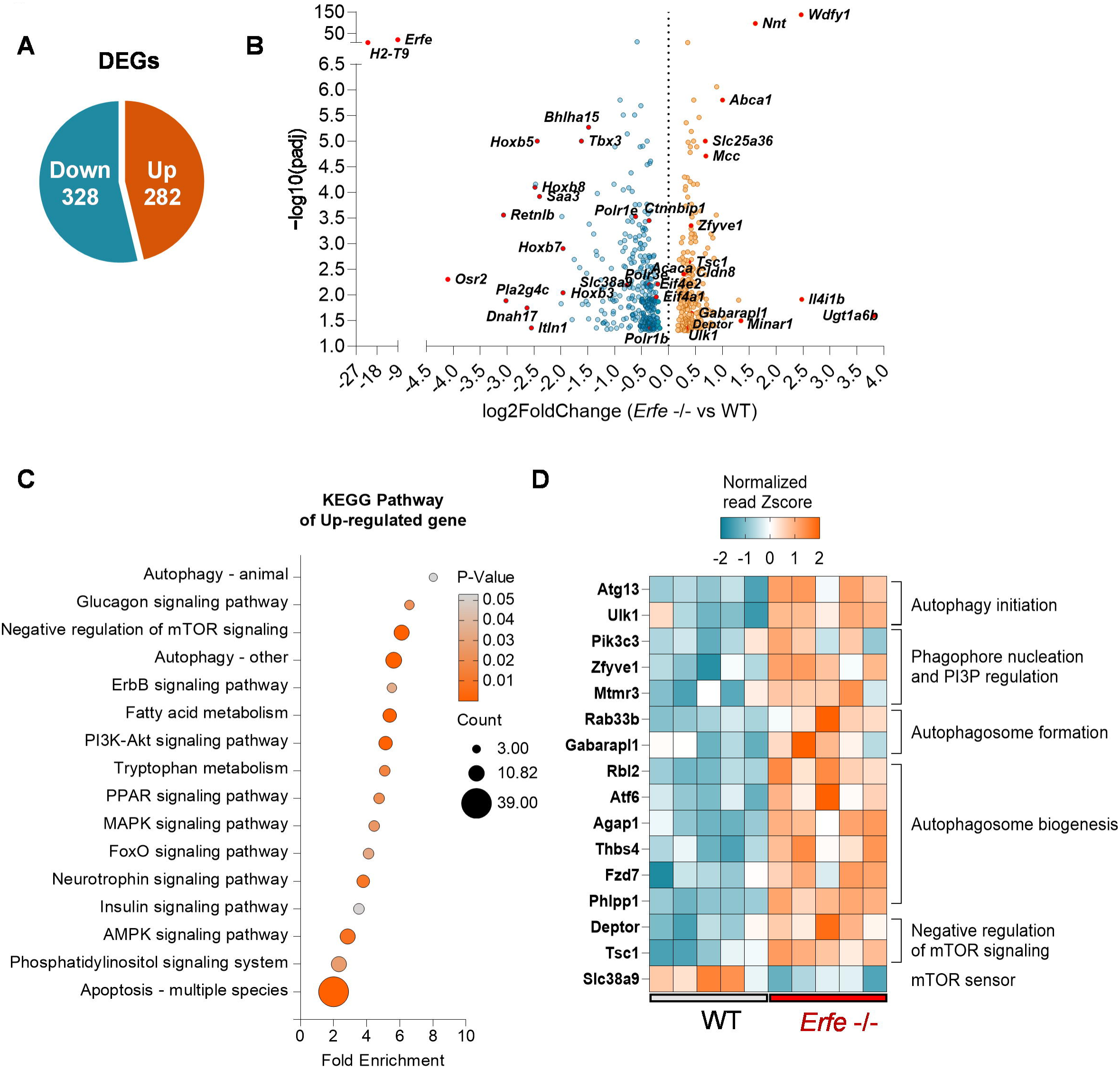
Transcriptomic analysis of WT and *Erfe* / colonic epithelium. (A) Pie chart showing the number of differentially expressed genes identified by RNA sequencing in the colonic epithelium of *Erfe-/-* mice compared with WT mice. (B) Volcano plot of differential gene expression. (C) KEGG-pathway analysis of upregulated genes. (D) Heatmap of selected differentially expressed genes in WT and *Erfe*-/- colonic epithelium. Genes shown in (B) and (D) had *q* values < 0.05. (E-F)

### ERFE activates mTORC1 pathway and represses autophagy in the intestinal epithelium

The regulation of mTOR signaling parallels previous observations that skeletal muscle-derived myonectin (an alias of ERFE) activates the mTOR signaling and suppresses starvation-induced autophagy in hepatocytes^11^. Importantly, activated mTOR signaling and reduced autophagy contribute to inflammation during IBD by impairing microbial clearance and intestinal barrier defense^39–41^. To examine the role of ERFE in the regulation of mTOR signaling and autophagy, we assessed the phosphorylation of S6 and 4EBP-1, two readouts of mTORC1 ^38^, and the protein levels of LC3 and p62, two commonly used markers of autophagy ^42^ in the colonic epithelium of WT and *Erfe-/-* mice. ERFE deficiency resulted in a marked reduction in phosphorylation levels of S6 and 4E-BP1 relative to the abundance of the unphosphorylated proteins or profilin, indicating a chronic reduction in mTORC1 activity **(Figure 4A, B)**. In line with low mTORC1 activity ^43^, this reduction is concomitant to a modest increase in S6 and 4E-BP1 protein abundance in the epithelium of *Erfe-/-* mice compared to WT. mTORC1 phosphorylates ULK1 on Ser 757 which blocks autophagy and the subsequent autophagosome formation ^44^. Interestingly, we observed that ULK1 inhibitory phosphorylation and total ULK1 protein abundance was reduced in the *Erfe-/-* epithelium whereas p62 protein levels were slightly elevated and LC3-II/I ratio was unchanged **(Figure 4C, D)** suggesting that autophagy is impaired by the chronic inactivation of mTORC1 in *Erfe-/-* epithelium. To assess whether ERFE modulates mTORC1 signaling in intestinal epithelial cells, HT-29 cells were treated with recombinant ERFE in the presence of decreasing concentrations of fetal bovine serum (10%, 5% or 1% FBS). Recombinant ERFE had no detectable effect in cells maintained in 10% FBS but a significant increase in the p70S6K phosphorylation, the kinase directly downstream of mTORC1, and to a lesser extent in S6 phosphorylation, was observed in cells cultured with 5% and 1% FBS **(Figure 4E, F)**. Total p70S6K and S6 levels and S6 phosphorylation were not influenced by ERFE or serum deprivation. Next, HEK293T cells expressing the pcDNA3-GFP-LC3-RFP-LC3ΔG reporter were treated with rapamycin (an inhibitor of mTOR) to induce autophagy in presence or absence of ERFE and chloroquine, an inhibitor of lysosomal degradation. Consistent with increased autophagic degradation of GFP-LC3, rapamycin markedly reduced the GFP/RFP ratio and this effect was blunted by the addition of chloroquine **(Figure 4G, H)**. Similarly, ERFE treatment restored the GFP/RFP ratio to a level comparable to that of untreated reporter-expressing cells, indicating that ERFE attenuates the induction of the autophagic flux by rapamycin. Collectively, these results show that ERFE triggers mTORC1 signaling to mitigate autophagy in the intestinal epithelium and that a chronic inactivation of mTORC1 in absence of ERFE leads to impaired autophagy indicating that ERFE is a functional regulator of autophagy in the intestinal epithelium.

**Figure 4:**
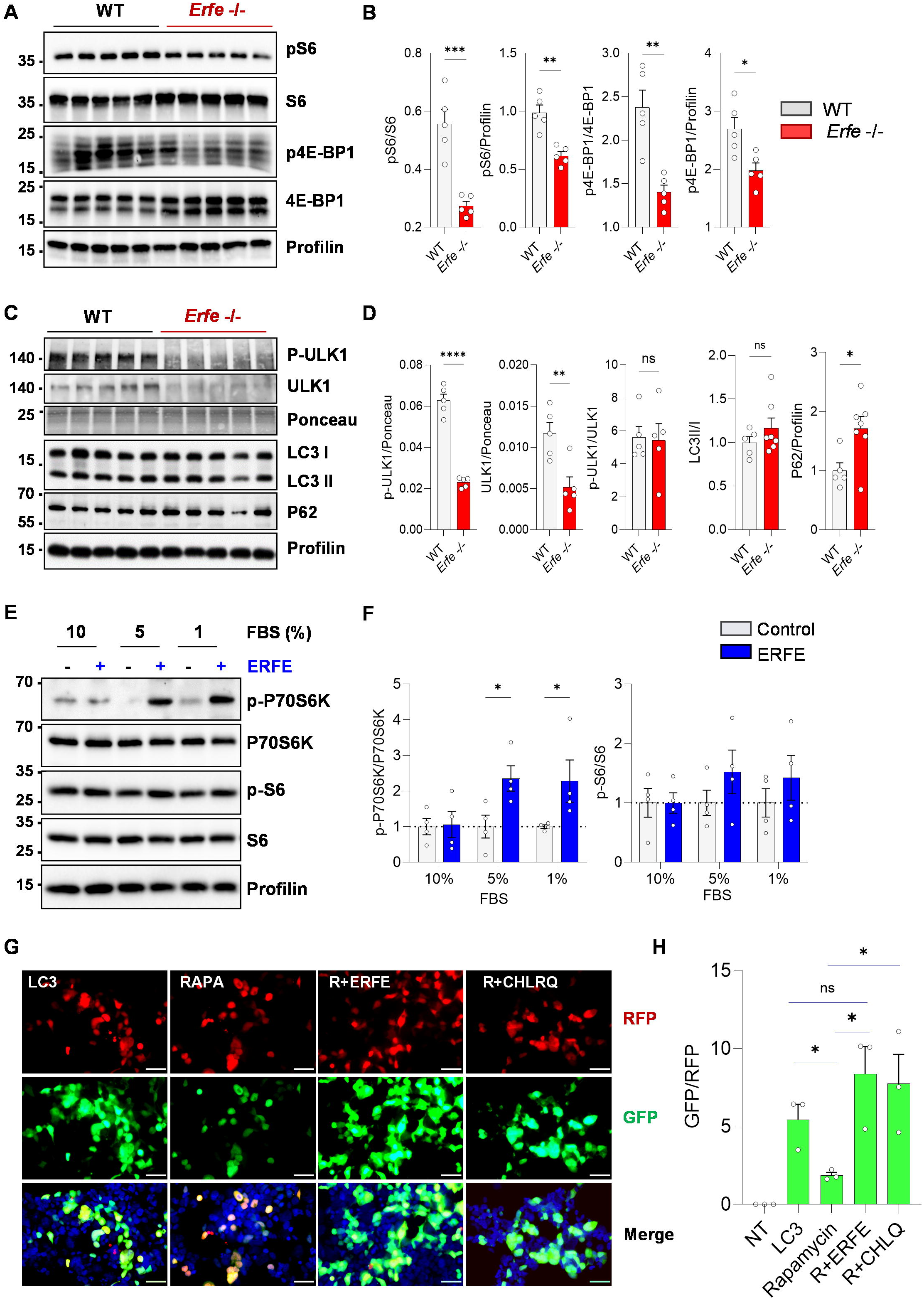
ERFE regulates mTOR signaling and autophagy in the colonic epithelium. (A, B) Western blot and normalizations of phosphorylated and total ribosomal protein S6, phosphorylated and total 4E-BP1 and Profilin (loading control) in total cell lysates from isolated colonic epithelium of WT and *Erfe*-/- mice. (C, D) Western blot and normalizations of phosphorylated and total ULK1, LC3 I and II, p62 and Profilin in total cell lysates from isolated colonic epithelium of WT and *Erfe*-/- mice. Ponceau staining reflects the total protein abundance. (E, F) Western blot analysis and corresponding normalization of phosphorylated and total p70 S6 kinase (p70S6K) and S6 in HT29 cells cultured with 10%, 5% or 1% fetal bovine serum (FBS) and treated with recombinant ERFE (5 µg/ml) for 30 min. (G) Fluorescence imaging of HEK293T cells transfected with the pcDNA3 GFP-LC3-RFP-LC3ΔG reporter and untreated (LC3), treated with rapamycin for 24 hours (RAPA) in presence of recombinant ERFE for 2 hours (R+ERFE), chloroquine for 16 hours (R+CHLRQ). Images show signal for RFP (red), GFP (green) and merged fluorescence with DAPI-stained nuclei. (H) GFP/RFP mean fluorescence ratio from three independent experiments was calculated. Scale bars represent 50µm. Data shown are means ± sem and were compared by (C, D) unpaired Student t-test or (F) Two-way ANOVA followed by Holm-Šídák’s multiple-comparisons test. *P<0.05, **P<0.01, ***P<0.001.

### ERFE is necessary for proper autophagic response during DSS-induced colitis

We next examined autophagy-associated proteins in colonic epithelium isolated from WT and *Erfe*-/- mice before and after DSS exposure. At baseline, colonic epithelial cells from *Erfe*-/- mice exhibited higher p62 protein levels than WT cells, whereas LC3-II/I were comparable between genotypes. While LC3-II/I remained unchanged by the treatment or the genotype following DSS exposure, p62 levels were nearly undetectable in WT colonic epithelial cells but remain elevated in *Erfe*-/- cells, resulting in markedly higher p62 levels in *Erfe*-/- epithelium compared to their WT counterparts **(Figure 5A, B)**. Consistent with p62 accumulation and lysosomal burden, expression of the marker of lysosome abundance LAMP1 (lysosome-associated membrane protein 1) were slightly increased in DSS-treated *Erfe-/-* mice **(Figure 5D, E)**. Interestingly, *Wdfy1* was among the most upregulated transcripts in the epithelium of *Erfe-/-* mice compared to WT mice **(Figure 3B).** WDFY1 assembles the CUL4A–DDB1–WDFY1 E3 ubiquitin ligase that marks damaged lysosomes for selective autophagic clearance ^45,46^. Elevated *Wdfy1* expression persisted in the epithelium of *Erfe-/-* mice compared to WT mice during DSS-induced colitis **(Figure 5F).** We did not detect any difference in *Wdfy1* expression in WT and *Erfe-/-* organoids or in WT organoids treated with ERFE **(Figure 5G)** indicating that ERFE does not directly regulate *Wdfy1* expression. This suggests that ERFE deficiency triggers a compensatory lysosomal stress response that may be insufficient to mount an effective autophagic response during colonic inflammation.

**Figure 5:**
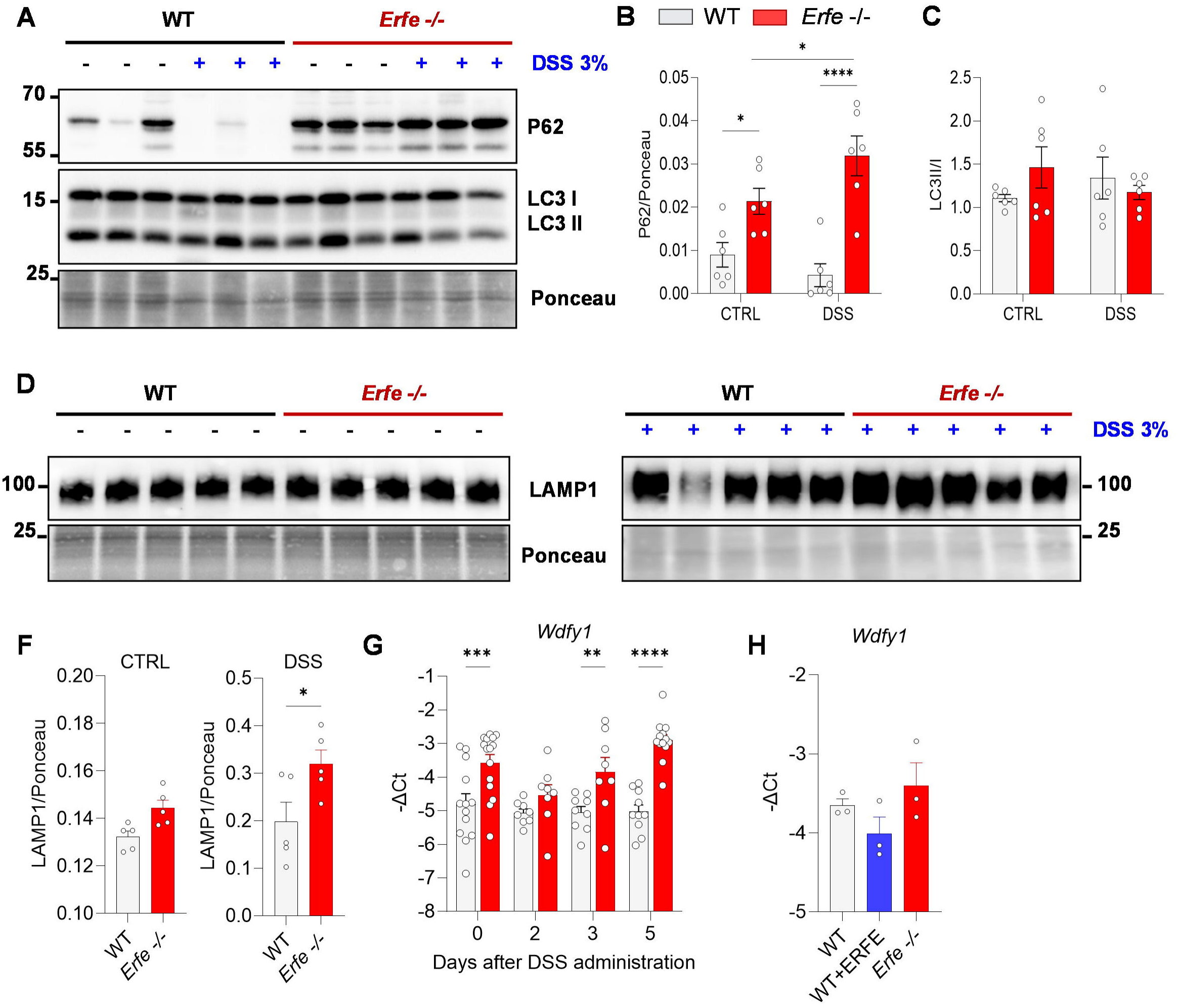
Ablation of *Erfe* leads to a blunted autophagic response in colonic epithelium during DSS-induced colitis. (A, B, C) Western blot analysis and quantification of p62, LC3-I and LC3-II, in isolated colonic epithelium from control WT and *Erfe -/-* mice and mice treated with DSS for 5 days. (D, F) Western blot analysis and quantification of LAMP1 in isolated colonic epithelium from control and DSS-treated (day 5) WT and *Erfe -/-* mice. *Wdfy1* mRNA expression in (F) the colon of WT and *Erfe-/-* during DSS-induced colitis and (G) mouse organoids. Protein abundance was normalized to total protein staining with Ponceau S whereas the ratio LC3I/II is shown. Data shown are means ± sem and were compared (B, C, E, F) by Two-way ANOVA followed by Holm-Šídák’s multiple-comparisons test or (G) by unpaired Student t-test. *P<0.05, **P<0.01, ***P<0.001.

### Erythroferrone limits epithelial cell proliferation

The WNT/ β-catenin pathway that regulates cellular proliferation of stem cells in the intestinal epithelium is also dependent on autophagy as β-catenin is targeted for autophagic clearance in autolysosomes ^47^. We separated the nuclear and cytoplasmic fractions from the colonic epithelium of WT and *Erfe*-/- mice and confirmed a more pronounced nuclear localization of β-catenin in *Erfe* -/- epithelial cells compared to WT samples **(Figure 6A-B).** No difference was observed in non-canonical WNT signaling, as shown by the phosphorylation level of the JNK isoforms p54 and p46 in WT and *Erfe*-/- colonic epithelium **(Supplemental Figure 4)**. Histological assessment of colon sections showed that *Erfe*-/- mice presented with a higher number of cells positive for the proliferation marker Ki-67 **(Figure 6C, D)** and longer crypt length **(Figure 6E)**. In line with increased absorptive surface, oral administration of 4-kDa FITC-dextran resulted in higher serum FITC-dextran concentrations in *Erfe* -/- mice compared to WT mice **(Figure 6F)**. Passage of 4kDa FITC dextran from the mucosal to serosal side was also greater in *Erfe-/-* colon biopsies mounted in Ussing chambers, indicating that paracellular intestinal permeability was increased in the absence of ERFE in physiological condition **(Figure 6G)**. To further assess the contribution of ERFE to epithelial morphogenesis, we used 3D jejunal organoids developed from WT and *Erfe-/-* crypt cells. WT organoids were predominantly found in the low-budding categories, with most structures displaying zero to two crypt-like buds **(Figure 6H)**. *Erfe*-/- organoids exhibited a marked increase in budding, characterized by a higher proportion of organoids bearing five to eight buds and a concomitant decrease in those bearing zero to two buds compared with WT controls. While ERFE-treated WT organoids showed only modestly reduced crypt budding, treatment of *Erfe*-/- organoids with recombinant ERFE shifted their distribution towards the low-budding categories and restored a profile comparable to that of WT cultures. This indicates that ERFE acts directly on the intestinal epithelium to restrain crypt budding and organoid morphogenesis. To determine whether this effect is conserved in humans, patient-derived colonic organoids were cultured in the presence or absence of recombinant ERFE. We observed that ERFE-treated organoids exhibited a significantly smaller area than untreated organoids **(Figure 6I)**, indicating that ERFE also restricts the growth of the human colonic epithelium. These results suggest that ERFE controls epithelial cell proliferation, crypt budding, and intestinal permeability.

**Figure 6:**
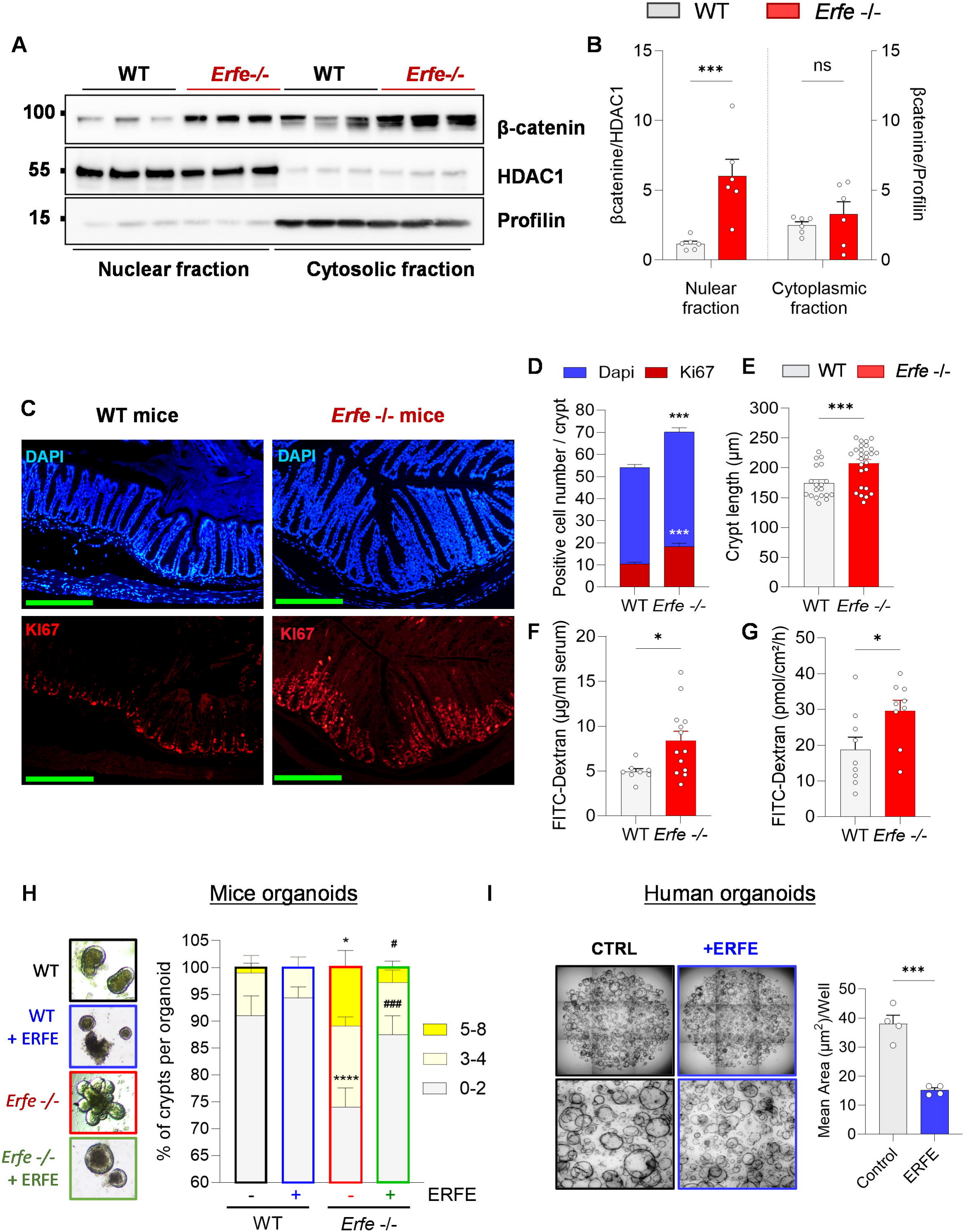
ERFE is an inhibitor of intestinal cell proliferation. (A, B) Western blot and quantification of nuclear and cytoplasmic β-catenin, HDAC1 and Profilin protein abundance in isolated colonic epithelium from WT and *Erfe*-/- mice (n=6 per genotype). β-catenin abundance was normalized to profilin or to HDAC1 in cytosolic and nuclear fractions, respectively. (C) Immunofluorescence for proliferation marker Ki-67 (bottom, red) and DAPI-stained nuclei (top, blue) on colonic sections from WT (left) and *Erfe-/-* (right) mice. Scale bar represents 200µm. (D) Quantification of Ki-67-positive cells (red) and total DAPI-stained nuclei (blue) per crypt in WT and *Erfe*-/- mice. (E) Colonic crypt length in WT (grey) and *Erfe*-/- (red) mice. (F) Paracellular permeability in colonic explants mounted in Ussing chambers. (G) Plasma FITC-dextran (4kDa) in WT mice 2 hours after oral gavage. (H) Brightfield imaging and quantification of crypt budding in jejunal organoids derived from wild-type (WT) and *Erfe -*/- mice, cultured with or without recombinant ERFE (5 µg/ml) for 4 days. (I) Brightfield imaging and quantification of human colonoid area following 10 days of culture in presence or not of recombinant ERFE. (B, C, D, E, G) Data shown are means±sem and were compared between WT and *Erfe-/-* mice by (B) Two-way ANOVA followed by Holm–Šídák’s multiple-comparisons test or by (B, C, D, E, G) unpaired Student t-tests. *P<0.05, ***P<0.001. (F) Data are means± sem of the percentage of crypts per organoid in three independent experiments and were compared between treatments by Two-way ANOVA followed by Holm-Šídák’s multiple-comparisons test. *P<0.05, ****P<0.0001 for comparisons to untreated WT organoids and ^#^P<0.05, ^####^P<0.0001 for comparisons to untreated *Erfe*-/- organoids.

## DISCUSSION

We first documented the expression of *Erfe* in the gut in 2014 but its function in the gastro-intestinal tract had never been explored. While *Erfe* expression colocalized with other known BMP antagonists at the base of colonic crypts, the hyperproliferative phenotype of the *Erfe-/-* epithelium is opposite to what would be expected of a BMP antagonist^35,36^. BMP 2 and 4 are the main BMP ligands promoting cell differentiation at the apical side of the crypts^18^ but ERFE exhibit a strong affinity only for BMP6 and 7^48^ and the affinity is heavily dependent on the multimerization state of ERFE ^49^, which is unknown in the gut.

We report that ERFE regulates the mTORC1 signaling, autophagy and cellular proliferation. mTORC1 is a central cellular pathway that senses nutrients, energy, oxygen and growth factors to drive anabolic growth and block catabolism^38^. Autophagy is a conserved cellular mechanism that degrades and recycles unnecessary or dysfunctional cell components^50^. The initiation of autophagy is under the control of mTORC1 that phosphorylates unc-51-like autophagy-activating kinase 1 (ULK1) at Ser 757, which prevents its activation^44^ and the formation of a phagophore ^44,51,52^. Ubiquitination of the cargo destined for degradation is recognized by sequestosome 1/p62/SQSTM1 receptor and the complex binds LC3-II at the surface of the phagophore ^53^. The phagophore grows around the cargo and seals into a double-membrane autophagosome that fuses with a lysosome to complete the degradation of the cargo ^54^.

We found that ERFE induces the mTORC1 signaling in the human colon carcinoma cell line HT-29 and the reduction in S6 and 4E-BP1 supports that mTORC1 signaling is blunted in *Erfe-/-* colonic epithelium ^38^. Consistent with the established inhibitory role of mTORC1 in autophagy initiation ^44^, acute ERFE exposure (2 hours) blocked the induction of autophagy by rapamycin. Intriguingly, a blockade of autophagy was also observed in the intestinal epithelium of *Erfe*-deficient mice despite reduced mTORC1 signaling which reflects the dual function of mTORC1 in regulating autophagy ^55,56^. While acute inhibition of mTORC1 promotes the initiation of autophagy, a chronically sustained attenuation of mTORC1-dependent protein synthesis may compromise the renewal of the autophagic machinery ^56,57^.

Indeed, when mTORC1 activation is restricted, ribophagic flux is induced ^58^ and hypophosphorylated 4E-BP1 sequesters the eukaryotic initiation factor 4E (eIF4E) ^59^ to block the initiation of cap-dependent translation ^60^. Combined with reduced S6 phosphorylation, this suggests that ribosomal biogenesis and protein synthesis capacity are reduced in *Erfe-/-* epithelium ^61,62^. We observed a slight increase in total S6 and 4E-BP1 protein abundance in the epithelium of *Erfe-/-* mice without any change in mRNA expression suggesting that the epithelium is stabilizing the existing translation machinery. Although 4E-BP1 accumulation is consistent with the documented stabilization of eIF4E-bound, hypophosphorylated 4E-BP1 under low mTORC1 activity ^43,63^, the parallel accumulation of total S6 with unchanged ribosomal protein transcripts is inconsistent with the canonical response to mTORC1 attenuation ^59^. Instead, this indicates an impaired ribosomal turnover and supports a defect in autophagy rather than a compensatory upregulation.

This translational repression also explains the reduced abundance in ULK1 despite an increase in *Ulk1* transcript levels which may represent a compensatory response to the depleted ULK1 protein pool. During prolonged starvation, restoration of ULK1 abundance has been shown to require mTOR-dependent protein synthesis ^56^. A reduction in mTORC1 signalling and ULK1 abundance has also been reported in the liver of mice subjected to a prolonged protein restriction ^57^. Thus, insufficient replenishment of ULK1 could prevent the initiation of autophagy in *Erfe*-/- epithelium mice despite the absence of mTORC1-mediated inhibition.

Limited autophagosome biogenesis and degradation could also explain the stable ratio of lipidated to non-lipidated microtubule-associated protein 1 light chain 3 (LC3; LC3-II/LC3-I) despite alterations of the autophagic flux ^64^. The accumulation of p62 protein without an increase in *Sqstm1* transcripts further supports a defective autophagic cargo clearance. While the initiation of autophagy is hampered in *Erfe-/-* epithelium, analysis of LC3 and LAMP1 protein abundance suggests that the autophagosome formation and the lysosomal compartment are normal compared to WT epithelium. We propose that in *Erfe-/-* epithelium, incomplete autophagic flux imposes chronic lysosomal stress at baseline. This defect is even more prominent during epithelial stress induced by DSS, as p62 is effectively cleared in WT but not in *Erfe*-/- epithelium. This defect may extend to selective autophagy and lysophagy which is essential for the removal of damaged lysosomes and the preservation of lysosomal function ^65^. The slight increase in LAMP1 abundance in the epithelium of DSS treated *Erfe-/-* mice compared to WT mice could reflect impaired lysosomal turnover and compensatory lysosomal biogenesis. Indeed, reduced mTORC1 activity promotes the activation of transcription factor EB (TFEB), a master regulator of lysosomal biogenesis ^66^.

WD repeat and FYVE domain-containing protein 1 (WDFY1) participates in an E3 ubiquitin ligase complex that targets lysosome-associated membrane protein 2 (LAMP2) for ubiquitination upon lysosomal damage to facilitate the initiation of lysophagy ^45^. Increased *Wdfy1* expression in *Erfe*-deficient epithelium may therefore reflect an adaptive epithelial response aimed at restoring lysosomal quality control. Compromised lysosomal homeostasis could further attenuate mTORC1 signalling as the lysosomal surface is a key site of nutrient-dependent mTORC1 activation ^67^and lysosomal membrane damage has been shown to suppress mTORC1 activity through galectin-8-dependent signalling ^68^. Furthermore, nutrient recycling through autophagy contributes to mTOR reactivation ^55^suggesting that impaired autophagic and lysosomal clearance maintain the repression of mTORC1, thus further limiting ULK1 replenishment. The increase in the lysophagy-initiating component *Wdfy*1 expression in *Erfe-/-* epithelium is consistent with a compensatory priming of the lysosomal quality-control machinery, analogous to the post-transcriptional accumulation of p62. A defective autophagy results in the accumulation of p62 and β-catenin. The cellular hyperproliferation observed at the base of the *Erfe-/-* crypts is in line with a defect in autophagy-driven clearance of β-catenin and a dedifferentiation signature triggered by the WNT signaling. Indeed, WNT and BMP signaling form opposite gradients with WNT signaling being higher at the crypt base ^18,69^. Activation of WNT signaling leads to the nuclear translocation of β-catenin and the activation of a transcriptional program that sustains proliferation ^70^. In absence of WNT stimulation, β-catenin is degraded in autolysosomes and impaired autophagic flux thus leads to β-catenin accumulation and ectopic signaling ^47^.

We did not find any ERFE polymorphism associated with an IBD trait ^71,72^ suggesting that ERFE is not a susceptibility gene but a modifier of colitis severity. This study identifies ERFE as a protective modifier of epithelial injury responses in the colon, acting through maintenance of mTORC1 output and autophagic completion in intestinal epithelial cells. mTORC1 in inflammatory bowel disease is a matter of timing and dose. Its activation in inflamed epithelium amplifies inflammatory programs ^40^ but intact signaling is necessary for the regenerative protein synthesis that restores the barrier after injury ^73^. The identification of the ERFE–mTORC1 axis as a candidate tuner of the epithelial response rather than a simple pro- or anti-inflammatory signal may lead to the design of new therapeutics for IBD. Direct therapeutic exploitation will require the demonstration that epithelial ERFE reconstitution rescues the sensitivity to injury *in vivo* and that tissue-restricted delivery strategies can mitigate the impact of ERFE on systemic homeostasis.

## Acknowledgements

The authors thank Rachel Balouzat and members of the INSERM US006 facility (Toulouse) for their technical assistance and help in the mouse breeding, and the platform Aninfimip, an EquipEx (‘Equipement d’Excellence’) supported by the French government through the Investments for the Future programme. Support for this work was provided by the French National Research Agency (ANR-16-ACHN-0002-01 and ANR-22-CE14-0076-01), and by the European Research Council (ERC) under the European Union’s Horizon 2020 research and innovation program (grant agreement no. 715491) to LK. The authors thank Xavier Mas Orea, Manon Bertin, Quentin Portier and members of the organoid facility at IRSD for technical assistance.

## Authorship Contributions

TM, US, AD, MS, LC, JP, FB performed experiments and analyzed data and wrote the manuscript; LK designed and supervised the study and analyzed data. TM and LK wrote the manuscript. All authors edited the manuscript.

