## Supplemental material for "Erythroferrone regulates intestinal epithelial homeostasis" (from another version of this preprint: version 1, 2026-12-16)

| **Score** | **Weight loss (%)** | **Fecal blood** | **Stool consistency** | **Appearance** |
| --- | --- | --- | --- | --- |
| 0 | 0 | Absent | Normal | Normal |
| 1 | >0-5 | Mild | Soft and/or poorly formed | Hunched posture |
| 2 | >5-10 | Hemorrhage | Diarrhea | Hunched posture and ruffled fur |
| 3 | >10-15 | - | - | Lethargic |
| 4 | >15-20 | - | - | - |
| 5 | >20 | - | - | - |

**Supplemental Table 1 : Determination of disease activity index (DAI)** based on weight loss, presence of fecal blood, stool consistency and general appearance. The maximum possible score was 12.

| **Parameter** | **Score 0** | **Score 1** | **Score 2** | **Score 3** |
| --- | --- | --- | --- | --- |
| Adhesions | Absent | 1 | 2 | > 2 |
| Feces | Normal | Soft and/or poorly formed | Diarrhea | - |
| Mucus | Absent | Present | - | - |
| Blood | Absent | Present | - | - |
| Ulceration | Absent | <1 cm | >1 cm | - |
| Strictures | Absent | One | Two | More than two |
| Oedema | Absent | Moderate | Severe | - |
| Hemorrhage | Absent | Blood in the lumen | - | - |
| Erythema | Absent | <1 cm | >1 cm | - |

**Supplemental Table 2 : Determination of macroscopic scores.** The colon was examined macroscopically for adhesions, stool consistency, mucus, blood, ulceration, strictures, edema, hemorrhage and erythema. Maximum possible macroscopic score was 17.

| **Parameter** | **Score 0** | **Score 1** | **Score 2** | **Score 3** |
| --- | --- | --- | --- | --- |
| Submucosal edema | Absent | Moderate | Severe | - |
| Vasculitis | Absent | Present | - | - |
| Mucosal architecture | Preserved | Mildly altered | Moderately altered | Complete loss |
| Mucosal inflammatory infiltration | Absent | Moderate | Severe | - |
| Muscularis thickening | Absent | Present | - | - |
| Crypt abscesses | Absent | Present | - | - |
| Goblet-cell depletion | Absent | Present | - | - |

**Supplemental Table 3 : Determination of microscopic scores.** Histopathological severity was determined according to submucosal edema, vasculitis, mucosal architecture, inflammatory infiltration, muscularis thickening, crypt abscesses and goblet-cell depletion.

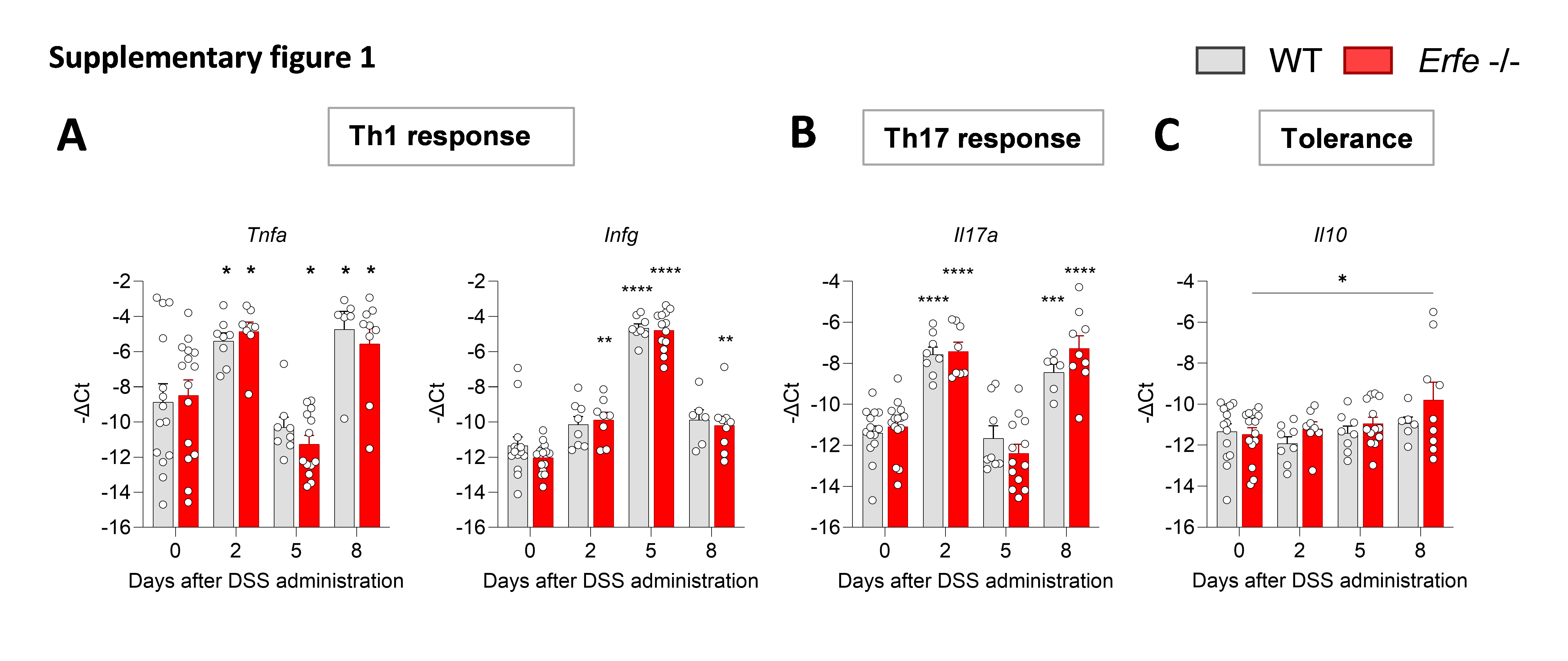

**Supplementary Figure 1: Inflammatory cytokine expression during DSS-induced colitis.** mRNA expression of *Tnfα* and *Ifnγ* (A), *Il17a* (B) and *Il10* (C) in the colonic epithelium of WT and *Erfe*-/- mice during DSS-induced colitis. Data shown are means ± sem of -ΔCt and were compared to mice at day 0 by Two-way ANOVA followed by Holm-Šídák’s multiple-comparisons test. *P<0.05, **P<0.01, ***P<0.001, ****P<0.0001.

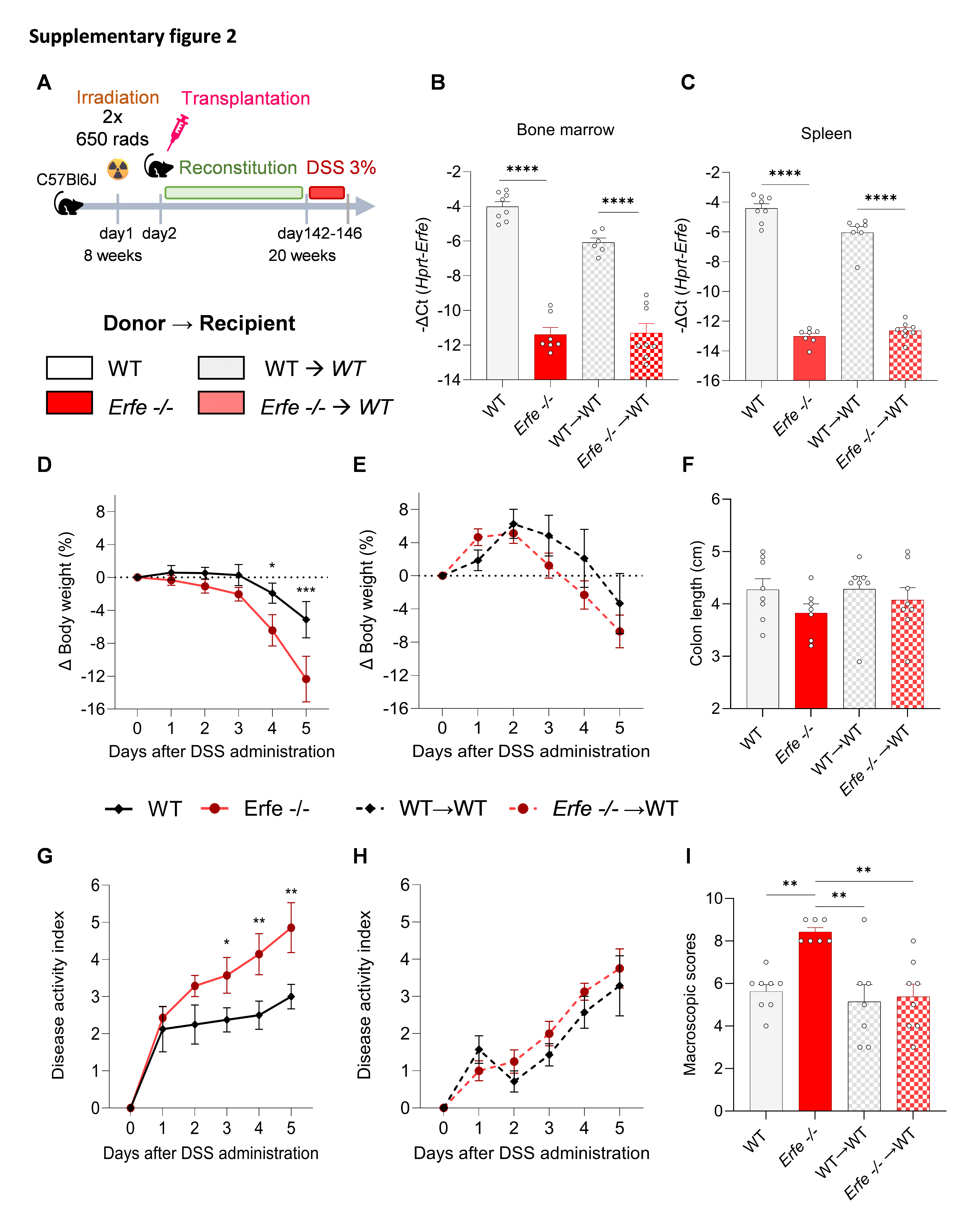

**Supplementary Figure 2: The protective effect of ERFE during colitis is not conferred by the hematopoietic compartment.** (A) Schematic representation of the bone marrow transplantation protocol. *Erfe* mRNA expression in bone marrow (B) and spleen (C) of age-matched non-chimeric WT and *Erfe*-/- mice and hematopoietic chimeras. Body weight change relative to day 0 in non-chimeric (D) and chimeric mice (E) during DSS-induced colitis. (F) Colon length after 5 days of DSS treatment. Disease activity index in non-chimeric (G) and chimeric mice (H) during DSS-induced colitis and (I) microscopic disease scores after 5 days. Data shown are means ± sem and were compared by One-way ANOVA (B, C, F, I) or Two-way ANOVA (D, E, G, H**)** followed by Holm-Šídák’s multiple-comparisons test. *P<0.05, **P<0.01, ***P<0.001, ****P<0.0001.

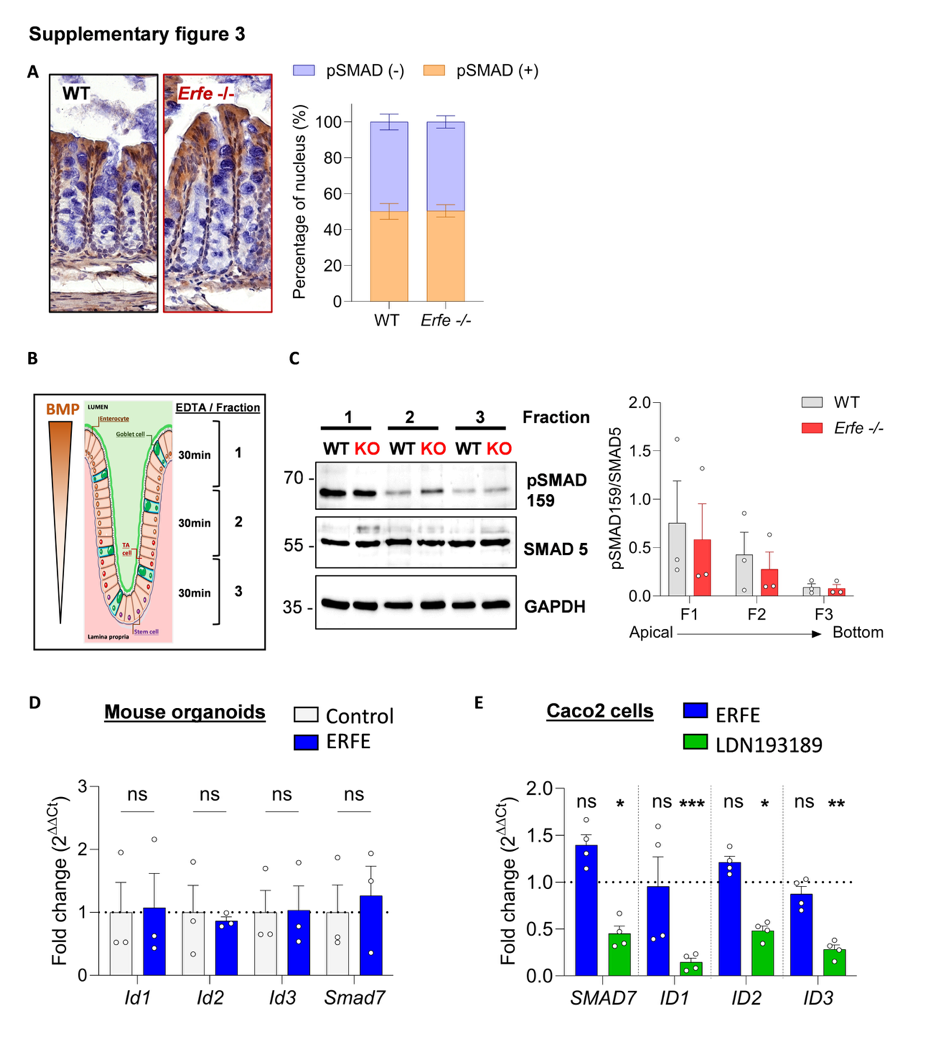

**Supplementary Figure 3: ERFE does not regulate the BMP/SMAD signaling pathway in the colon.** (A) Immunohistochemical staining for phosphorylated SMAD1/5/9 (pSMAD159) in colonic sections from wild-type (WT) and *Erfe-*/- mice and quantification of the percentages of stained nuclei per crypt. (B) Schematic representation illustrating the BMP/SMAD gradient along the colonic crypt axis and the epithelial fractions collected from the colon of WT and *Erfe-*/- mice. (C) Western blot analysis of pSMAD159, total SMAD5 and GAPDH protein abundance in protein extracts from the colon epithelial fractions and corresponding pSMAD159-to-SMAD5 ratio of three independent experiments. (D) Fold change of the BMP target genes *Id1*, *Id2*, *Id3* and *Smad7* mRNA expression in WT mouse jejunal organoids cultured in two dimensions and treated with recombinant ERFE (5µg/ml) for 48 hours relative to untreated controls. (E) Fold change of *ID1*, *ID2*, *ID3* and *SMAD7* mRNA expression in Caco-2 cells treated overnight (16 hours) with recombinant ERFE (2 µg/ml) or the BMP inhibitor LDN-193189 (100nM) relative to the control condition. (C-E) Data shown are means ± s.e.m of three to four independent experiments and were compared to control cells by Two-way ANOVA followed by Holm-Šídák’s multiple-comparisons test. *P<0.05, **P<0.01, ***P<0.001, ****P<0.0001.

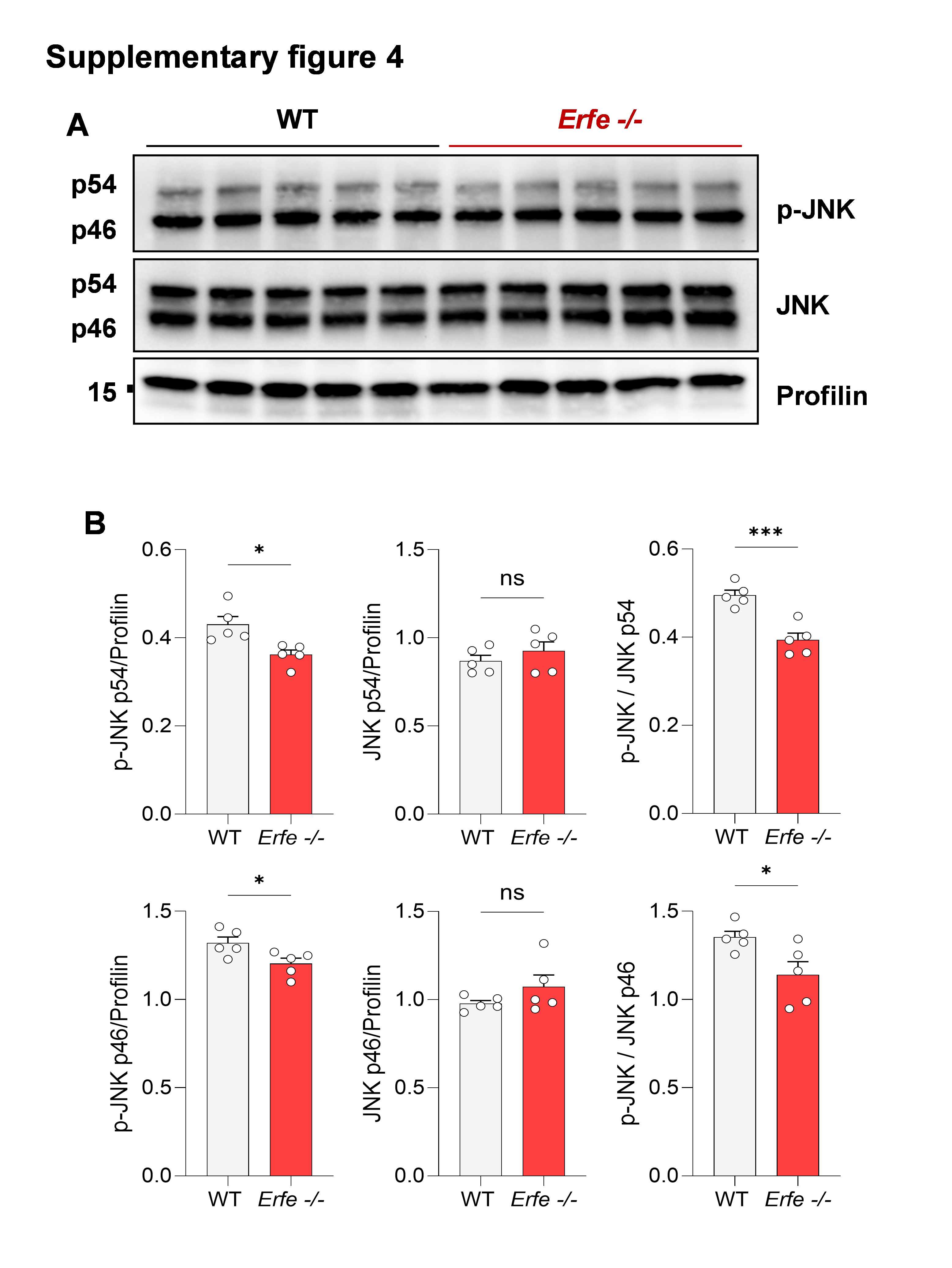

**Supplementary Figure 4 : ERFE does not regulate the noncanonical WNT signaling pathway in the colon.** **(A, B)** Western blot and quantification of total cell lysate P-JNK isoforms (p54 and p46), JNK and profilin from isolated colonic epithelium of WT and *Erfe*-/- mice (n=5 per genotype). Data shown are means ± sem and were compared by unpaired Student t-tests: *P<0.05, ***P<0.001.
